# The Speed of Immunity: Sub-Second Neurochemical Signaling from CD4+ T Cells

**DOI:** 10.64898/2026.12.03.771103

**Authors:** Jordan M. Seibold, Farzaneh Asadpour, Alexandra K. Brooke, Thepuni K. Arachchillage, Sarbeshwar Ojha, Ian Bain, Robert T. Kennedy, Ashley E. Ross

## Abstract

The neuroimmune system is a complex network regulated by small chemical messengers released from resident immune and neuronal cells. Catecholamines, such as dopamine along with indoleamines like serotonin, play crucial roles as chemical messengers, facilitating the initiation and propagation of signals between neurons and immune cells. Despite this, the mechanisms and dynamics underlying the signaling process remain largely unexplored. The presence of intracellular machinery to synthesize and interact with neurotransmitters within T lymphocytes has been known for over a decade; however, direct measurement of neurotransmitter secretion in real-time from immune cells has not been possible. Here, we demonstrate that CD4+ T cells can release neurochemicals on a sub-second time scale for the first time. To achieve this, we employed fast-scan cyclic voltammetry (FSCV), which enables the measurement of subsecond fluctuations in electroactive neurochemical release. This work provides direct evidence that T cells are capable of releasing neurotransmitters on timescales relevant to neurons, potentially as a feedback communicator to resident sympathetic neurons in host immune organs. This work establishes a shift in the paradigm that immune signaling is slow and provides direct evidence that they are capable of rapid release consistent with communication.

## Introduction

A comprehensive understanding of immunity necessitates a thorough exploration of the intricate interactions between immune cells and neurotransmitters including communication at the neuron-immune synapse. Neurotransmitter release by immune cells is poorly understood and difficult to study, yet this type of neuron-immune crosstalk and its dysregulation is suspected to contribute to many neurodegenerative diseases and autoimmune-related disorders^1,2^. It was discovered that several immune cells possess the machinery to both synthesize and interact with many neurotransmitters including dopamine (DA) and serotonin (5-HT)^3–6^. Despite this, the precise mechanisms and dynamics of immune cell-derived neurochemical signaling is not fully understood. Current paradigms hold that immune cell secretion of neurotransmitters does not occur on a subsecond timescale as in neurons and is therefore not capable of rapid communication with similar cellular language. However, there are currently few experimental systems capable of examining neurotransmitter release by immune cells on the subsecond timescale. Recent work suggests that the initial steps in an immune response may be governed by neurochemicals, which could be signaling on a rapid timescale but rapid neurochemical release has yet to be observed. occur immediately ^4,7^. Here, we overcome this fundamental gap by adopting a classical tool in neuroscience, fast-scan cyclic voltammetry (FSCV) to measure direct subsecond secretion of neurochemicals from isolated CD4+ T cells. We show, for the first time, that T cells have the ability to release neurochemicals on a subsecond timescale, similar to the timescale of neuronal release of neurotransmitters. The dynamic communication capabilities of T cells opens up a new area of research focused on dynamic neuron-immune interactions, potentially leading to a broader understanding of neuroimmune communication breakdowns in a variety of inflammatory and neurodegenerative diseases.

The neuroimmune system is made up of a highly interconnected network of cells including neurons, glial cells, lymphocytes, and macrophages that talk to each other through a multitude of chemical signaling molecules^9–13^. These chemical messengers primarily include cytokines^14–16^, peptides^17^, as well as the neurotransmitters dopamine, serotonin, and norepinephrine^5,10,18–22^.Cytokines, which are signaling proteins^23,24^, are generally responsible for stimulating immune responses between immune cells^23,24^. They also have influence and crucial roles in the nervous system and have even been shown to be released from neuronal cells^25–27^. These signaling proteins stimulate neuronal responses by binding to their respective receptors on nearby neurons^28,29^. Overall, cytokine signaling sets in motion a wide variety of important processes in the neuroimmune network. Some of the most important mechanisms that result from this interaction are maintaining neural network homeostasis^30^, communication between both systems^31^, and instigating and coordinating immune responses^32,33^. Likewise, chemical messengers called chemokines are important protein signaling molecules involved in attraction and recruitment of nearby immune cells and are important for controlling the migratory nature of immune cells. Overall, protein signaling molecules are a key aspect of immunity and have been a target of mechanistic research for decades. Despite their importance, small chemical messengers, specifically neurotransmitters and neurohormones, are becoming at the forefront of focus for being equally important in immunity.

Neurotransmitters are mostly small organic chemical messengers, used primarily by the nervous system, to communicate a wide variety of messages^10,18,34–37^. These molecules are classically thought to be synthesized and released by neurons;^38^ however, in recent decades, it has been discovered that immune cells, like T cells^39,40^ and dendritic cells^41^ are capable of synthesizing, releasing, and interacting with various neurotransmitters like dopamine^39,40^ and serotonin^42,46^. Dopamine (DA), a crucial catecholaminergic neurotransmitter is predominantly synthesized in neurons^34,44^, and is vital for locomotion, movement^44^ , emotion^47,48^, and reward-seeking behavior,^49^. Prior research shows that a subclass of T cells, regulatory T cells, use DA as an immunomodulatory molecule, and that DA functions in an autocrine/paracrine manner to suppress Treg function^50–52^, suggesting that immune-cell derived DA is important for basic immunobiology and physiological function^53,54^. Likewise, several recent reports have suggested a more broad role of dopamine in the immune system, including functioning as a key regulator in T cell biology^21,50^. Serotonin, another prominent neurotransmitter plays a critical role in mood regulation^55–57^, appetite^58^, energy^59,60^, among many other important functions. Like dopamine, serotonin has also been implicated in many immune-related functions^61–63^. Additionally, the molecular machinery is present within T cells to interact and synthesize indoleamine neurochemicals^63^. These two neurotransmitters, among many others, collectively contribute to an extensive communication and defense network interconnecting the body’s nervous and immune systems. This complex, multicellular network, is beginning to be unraveled; yet there still remains much to be discovered to fully understand the complexity of neuro-immune interactions. Here, we provide evidence that CD4+ T cells can communicate using neurochemicals in a dynamic and rapid way, which provides significant information for future studies focusing on neuroimmune signaling.

T cells play an important role in maintaining immune health and homeostasis through many critical functions. These include orchestrating the immune response by coordinating various components of the immune system^64^ ^65^, activating other immune cells such as B cells and macrophages^66^ ^67^, and strategizing the immune attack against specific pathogens^67^ ^68^. Like other immune cell types, T cells encompass various subtypes, each with distinct functions and capabilities. The two primary categories of T cells in the immune system are CD8+ T cells ^69^ and CD4+ T cells^70^. CD8+ T Cells, also known as cytotoxic T cells, are primarily responsible for killing infected and diseased cells^71^ as well as creating immunological memory^72,73^. Our work focuses particularly on signaling from CD4+ T cells, also known as T helper cells^74^. Their main responsibilities are to orchestrate immune responses^68^, recruit immune cells to the location of injury or infection^7^, activate other immune cells like B cells^75^, and to create immunological memory^76^, among many other important functions. CD4+ T cells are prevalent all throughout the body including the thymus^77^ ^78^, spleen^79^, lymph nodes^80^, and blood^81^ therefore it is imperative to understand their ability to signal with a variety of cell types and with different “cellular language” including neurochemicals. It has long been known that T cells have receptors for neurotransmitters such as dopamine^82,10^, serotonin^82^, and glutamate^82^. Binding of these neurotransmitter receptors can activate important cell functions like proliferation^82^, migration^82^, and marker expression^82^. This indicates that the local nervous system environment can influence immune signaling and health through the release of neurotransmitters. Further studies have discovered the synthesis and possible release capability of other neurotransmitters like histamine^83^ and GABA^84^ from immune cells aiding to the complexity in their crosstalk.

Here, we have used a well-established technique in the neuroscience community, fast scan cyclic voltammetry (FSCV)^85^ , to measure subsecond fluctuations in neurochemicals from isolated CD4+ T cells. This technique is capable of detecting electroactive neurotransmitters including, dopamine^86^, serotonin^87^ ^88^, norepinephrine^89^, and histamine^90^. Upon calcium influx through ionomycin administration, we observed almost instantaneous changes in extracellular levels of neurochemicals in the extracellular space. Through targeted transport inhibition and mass spectrometry, we have provided preliminary evidence of the likely identity of the rapidly released neurochemicals. Although much work is still to be done to properly identify the specific neurochemicals and their function in T cell biology, our early work provides evidence suggesting possible subsecond serotonin secretion from CD4+ T cells. Prior research has suggested a significant role of both dopamine and serotonin in T cell biology; however, our data suggests that serotonin may play a more important role than previously speculated. Overall, this work not only reveals the dynamics of neurochemicals but provides preliminary evidence that serotonin may be an important molecule used by CD4+ T cells.

## Materials and Methods

### Cell Isolation

All animal experiments were approved by the Institutional Animal Care and Use Committee (IACUC) at the University of Cincinnati. Female C57/BL6 J mice (Jackson Laboratories, Bar Harbor, ME, USA; Research Resource Identifiers, RRID: IMSR_JAX:000664) aged 6–12 weeks were group housed (5/cage) in the vivarium at the Laboratory Medical Services (LAMS) department at the University of Cincinnati. Food and water were freely available in the cage with a 12-hour light/dark cycle. For CD4+ T cell isolation, spleens were removed and placed in a small 35 mm petri dish with 1 mL of EasySep™ Buffer (STEMCELL). The spleen was then crushed through a 70 μm strainer with the back end of a syringe plunger and rinsed with 5 mL of the EasySep™ Buffer. 5 mL of the cell suspension mixture was transferred into a 15 mL centrifuge tube and spun for 5 minutes at 400 XG and then resuspended in EasySep™ Buffer. Cells were then counted on an upright phase contrast microscope (Zeiss). The cell density that can be used with the described antibody and beads quantities in this isolation procedure (Biolegend MojoSort™ Mouse CD4+ T Cell Isolation Kit) is 1 x 10^7^ cells/mL. For magnetic bead labeling, 10 µL of biotinylated antibody cocktail was added per 10 cells, mixed, and incubated on ice for 15 minutes. After labeling, 10 µL of Streptavidin Nanobeads was added per 10 cells and incubated for an additional 15 minutes on ice. Following incubation with the antibodies and nanobeads, 2.5 mL of EasySep™ Buffer was added to the tube and the tube was placed in a MojoSort Magnet for 5 min (Biolegend). After 5 min, the remaining solution contained the CD4+ T cells and the solution was poured into a petri dish for culture.

### Calcein Staining for Imaging

Viability of cells was confirmed using Calcein AM labeling. A subset of cells was incubated with 5 uL stain (stock concentration was 1mg/mL) per 10 mL of cells for 15 min. Cells were then washed and resuspended in culture media. Images were taken using a Zeiss AxioZoom microscope with the GFP filter.

### Pharmacology Experiments

Following cell isolation, cells were placed at a density of 10^6^ in 35 mm petri dishes in EasySep™ buffer and placed in a 37°C/5 % CO2 culture incubator until use for 5 hrs either with a pharmacological agent or without (control). For pharmacology studies, the following drugs were separately incubated with the cells at a concentration of 1 μM for 5 hours: Reserpine (MedChem Express HY-N0480) to inhibit the vesicular monoamine transporter (VMAT 1), GBR 12909 (Tocris) to inhibit the dopamine transporter (DAT), and Citalopram Hydrobromide (Tocris) to inhibit the serotonin transporter (SERT).

### Confirmation of cell viability after drug incubation

Following cell isolation, cells were counted using trypan blue exclusion with a hemocytometer on an upright phase contrast microscope (Zeiss). The cells were then seeded into three separate 96-well plates corresponding to three different drug incubation time points (0 h, 2.5 h, and 5 h). Each well contained 2 × 10^5^ cells in 100 µl of EasySep™ buffer. After a 1-hour recovery period in the incubator, 1 μM of reserpine was added to the designated wells and incubated for the respective time points (0 h, 2.5 h and 5 h). Reserpine was chosen as the agent of choice to validate cell viability after drug incubation due to its dramatic impact on cell physiology (blocking vesicular packaging) and documented impact on cell health (Table S1). Due to its minimal impacts on cell viability in these studies, the transport inhibitors were not expected to significantly impact cell health within these same conditions and were therefore not tested.

At the end of each incubation period, 70 µL of freshly prepared XTT working solution (Invitrogen) was added directly to each well. Plates were then incubated at 37°C for 4 hours. Following incubation, the absorbance was read at 450 nm and 660 nm using a BioTek Synergy 4 (Agilent) plate reader. The absorbance at 450 nm is the XTT-specific absorbance while the 660 nm absorbance is used to eliminate non-specific absorbance such as the background signal contributed by cell-debris. The following equation was used to calculate the percentage cell viability at 0 h vs 5 h after drug incubation.

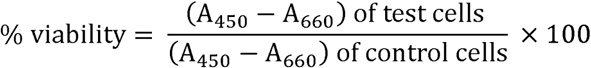

### Neurochemical Assessment using LC-MS/MS

CD4+ T cells were isolated as described above. Cells were spun down and resuspended in a low volume 100-200 µL of EasySep™ Buffer and split into two tubes: control (no stimulation) and 100 µM ionomycin for 30 min. Following the 30 min treatment, cell samples were centrifuged, and the supernatant was removed and frozen. Prior to LC-MS/MS analysis, samples were derivatized by adding 5 μL of 100 mM sodium carbonate, 5 μL BzCl (2% (v/v) in acetonitrile), and 5 μL internal standard mixture. LC-MS/MS analysis was performed using a Thermo Vanquish Flex UHPLC interfaced to a Thermo TSQ Quantum triple quadrupole mass spectrometer using a Phenomenex Kinetex C18 chromatography column (150 x 2.1mm, 1.7 µm, 100 Å). Mobile phase A and B consisted of water containing 10 mM ammonium formate/0.15% formic acid (v/v) and acetonitrile, respectively. The gradient used was initial, 5% B; 0.01 min, 19% B; 0.68 min, 26% B, 1.05 min, 75% B; 1.8 min, 100% B; 2.18 min, 100% B; 2.28 min, 5% B; 3.00 min, 5% B at 600 μL/min. The autosampler was kept at 10 C, and the column was held at 55 C with 7.5 µL injection volumes^91–93^.

### Real-Time Recording of Subsecond CD4+ T cell Signaling

Fast-scan cyclic voltammetry (FSCV) at carbon-fiber microelectrodes was used to measure subsecond release of neurochemicals from stimulated and unstimulated T cells. The potential waveform scanned from -0.4 V to 1.3 V at a scan rate of 400 V/s and a frequency of 10 Hz. Potentials were applied to the electrode using a Pine WaveNeuro potentiostat. This waveform was used because it enables catecholamine and indoleamine detection. The carbon-fiber microelectrodes were made by pulling a single carbon fiber (5-10 μM diameter) through a glass capillary and pulled into two using a pipette puller (Narishige). Following pulling, the carbon fiber protruding from the capillary was cut to a length of ≈150 μM under a microscope. The back end of the capillary was filled with 1 mM KCl to provide electrical connection. For experiments, the electrode was strategically placed near a population of cells using a micromanipulator. The waveform was applied to the electrode vs. an Ag/AgCl reference electrode. A microinjector pipet was also placed in the cell plate, approximately 100 µm from the carbon-fiber electrode. The microinjector pipette was backfilled with 100 µM ionomycin (dissolved in DMSO and EasySep™ Buffer) and during experiments, was locally applied using a UPump microinjector (World Precision Instruments). The injection pressure was set to 10.0 PSI, the compensation pressure set to 0.41 PSI and the pulse duration was 0.80 seconds. A microinjector was used to deliver a pL bolus of drug to cells locally near the electrode. The electrode was first equilibrated at high frequency (60 Hz) for 10 minutes followed by 10-20 min at the normal waveform application frequency (10 Hz). After electrode equilibration, a short bolus of ionomycin was immediately injected into the plate and data was collected continuously for 1 hr. For pharmacological studies, the cells were tested in the same way after incubation in drug for 5 hrs. Figure 1 shows a schematic of the experimental set-up and example FSCV data collected from CD4+ T cells.

**Figure 1:**
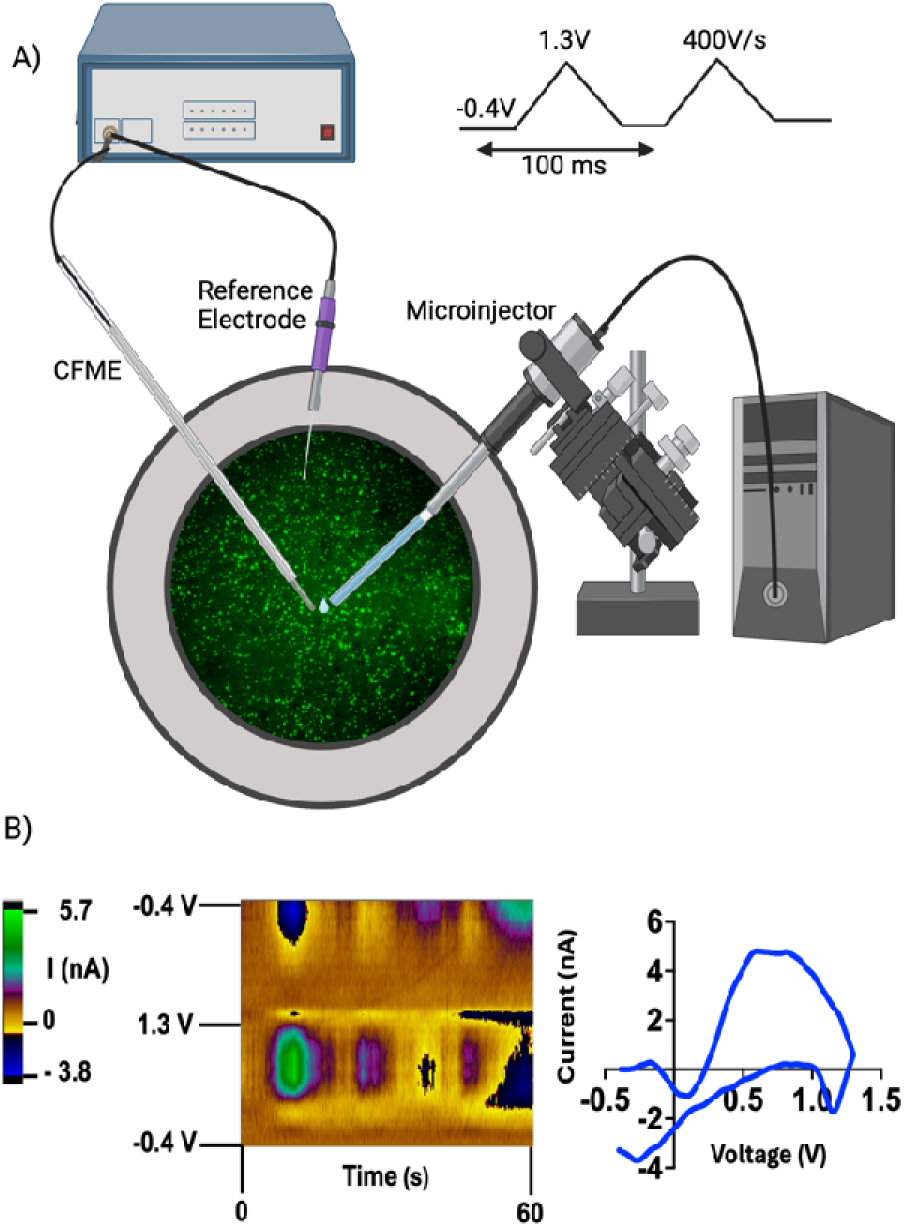
A) Schematic of experimental set up. The image is a fluorescent image of CD4+ T cells labeled with Calcein AM. Schematic shows placement of the electrode in the vicinity of the microinjector for targeted stimulation and measurement. An example of raw data generated from CD4+ T cells. The false color represents potential on the y-axis, time on the x-axis and current in false color. An example cyclic voltammogram (CV) is shown to the right. A characteristic oxidation peak at ∼0.7 V and reduction peak at -0.1-0.2 V was observed. A small “shoulder” on the oxidation peak was observed indicating potential co-release. *Schematic made in Biorender

### Flow Cytometry

CD4+ cells were isolated and resuspended in 2% fetal bovine serum in cell staining buffer at a concentration of 5-10 × 10 cells/mL. The cell suspension was distributed at 200 μL per tube, equating to 5-10 × 10 cells per flow cytometry tube. Cells were stained using the Zombie UV Fixable Viability Kit (BioLegend, 423108) according to the manufacturer’s protocol. Following viability staining, cells were blocked with 2 μg of TruStain FcX™ PLUS (anti-mouse CD16/32) Antibody (BioLegend, 156604) on ice for 10 minutes^94^. Next, cells were stained for 30 minutes on ice and in the dark with two separate staining panels. Both panels included extracellular markers for T cells but differed in the transporter markers used. Panel A included antibodies against DAT and SERT, while Panel B included an antibody against VMAT1. For both panels, the following extracellular markers were used: CD3+ Brilliant Violet 510 (BioLegend, 100233) and CD4+ APC-Fire 750 (BioLegend, 100459). Additionally, Panel A was stained with a serotonin transporter antibody conjugated to Alexa Fluor 488 (Thermo Fisher Scientific). After the extracellular staining, cells were washed with 2 ml of cell staining buffer by centrifugation at 350 XG for 5 minutes. The cells were then resuspended in 250 μL of FluoroFix Buffer (BioLegend) and incubated at room temperature for 20 minutes for fixation. Following fixation, cells were washed once with cell staining buffer and three times with intracellular stain wash buffer (BioLegend). For intracellular staining, cells were resuspended in intracellular staining buffer and stained for 30 minutes with the following antibodies: Anti-Dopamine Transporter antibody conjugated to Alexa Fluor 594 (Abcam, ab302834) for Panel A, and VMAT1 antibody conjugated to FITC (Biorbyt, orb103709) for Panel B. After staining, the cells were washed twice with intracellular stain buffer and once with cell staining buffer. The fixed and stained cells were resuspended in 0.5 mL of cell staining buffer and analyzed using a BD LSRFortessa flow cytometer. Appropriate controls included single-stain controls for each antibody, fluorescence minus one (FMOs) control, and a viability control, prepared by treating cells in a 60°C water bath for 30 minutes. Data analysis was performed using FlowJo software.

### Statistics

The statistical analysis was completed using Graphpad Prism V 10 (GraphPad Software Inc., La Jolla, CA, USA). Nonparametric Kruskal-Wallis post-tests with parametric ordinary one-way Anova’s were used to compare no-drug to cells exposed to pharmacological agents to compare the changes in concentration, interevent time, duration, and number of signaling events. All of the data is presented as mean ± standard error of the mean (SEM). The statistical significance was determined at p < 0.05. n represents number of cell plates.

## Results and Discussion

We have discovered subsecond, Ca^2+^ dependent, release of neurochemicals from CD4+ T cells. (Figure 1B, example data). Ionomycin was used to induce calcium influx into the cell to trigger release. Upon local delivery of ionomycin using a micropipette injector near the cells, a rapid and sustained release pattern was detected using FSCV at carbon-fiber microelectrodes. Notably, we discovered spontaneous release from T cells prior to any ionomycin administration, suggesting for the first time that T cells are capable of releasing neurochemicals without any external stimulus; however, to detect robust and sustained signaling, cells needed to be stimulated with ionomycin. Ionomycin causes Ca^2+^ influx into the cells to induce Ca^2+^ dependent secretion and T cell activation via bypassing the T-cell receptor (TRC)^95^. Figure 1B shows example data generated for T cells. The false color plot illustrates the potential applied on the y-axis, time on the x-axis, and current in false color. The representative cyclic voltammogram (CV) demonstrates an oxidation peak at ∼0.6-0.7 V and a reduction peak at ∼ - 0.1-0.2 V: these peaks correspond with the oxidation and reduction peaks for catecholamines^96^ and of serotonin^87^. The color plot is a unique feature of FSCV, enabling the monitoring of neurochemical release events over time. Each event (aggregated release) was quantitated by calculating the concentration (by converting current to concentration using a standard curve), duration of event (at half maximum), and the interevent time. Notably, we observed that upon acute ionomycin administration, the cells began to release neurochemicals in a transient manner over a period of at least 27 min after administration. We speculate that these bursts could represent isolated release events from CD4+ cells within the vicinity of the electrode surface. To help in peak identification, we performed pharmacological experiments manipulating various transport mechanisms in conjunction with FSCV recording.

### Flow Cytometry

CD4+ T lymphocytes express a wide variety of transporters, both intracellular and membrane bound that can interact with various catecholamines and indoleamines. In this study, we used flow cytometry to 1) confirm the identity and purity of freshly isolated CD4+ T cells (isolation procedure described above) and 2) to evaluate the presence and quantify expression of several specific monoamine transporters. We specifically analyzed the cells for the presence of monoamine transporters, including dopamine transporter DAT (Alexa Fluor 594), serotonin transporter SERT (Alexa Flour 488), and vesicular monoamine transporter 1 VMAT1 (FITC) (Figure 2).

**Figure 2:**
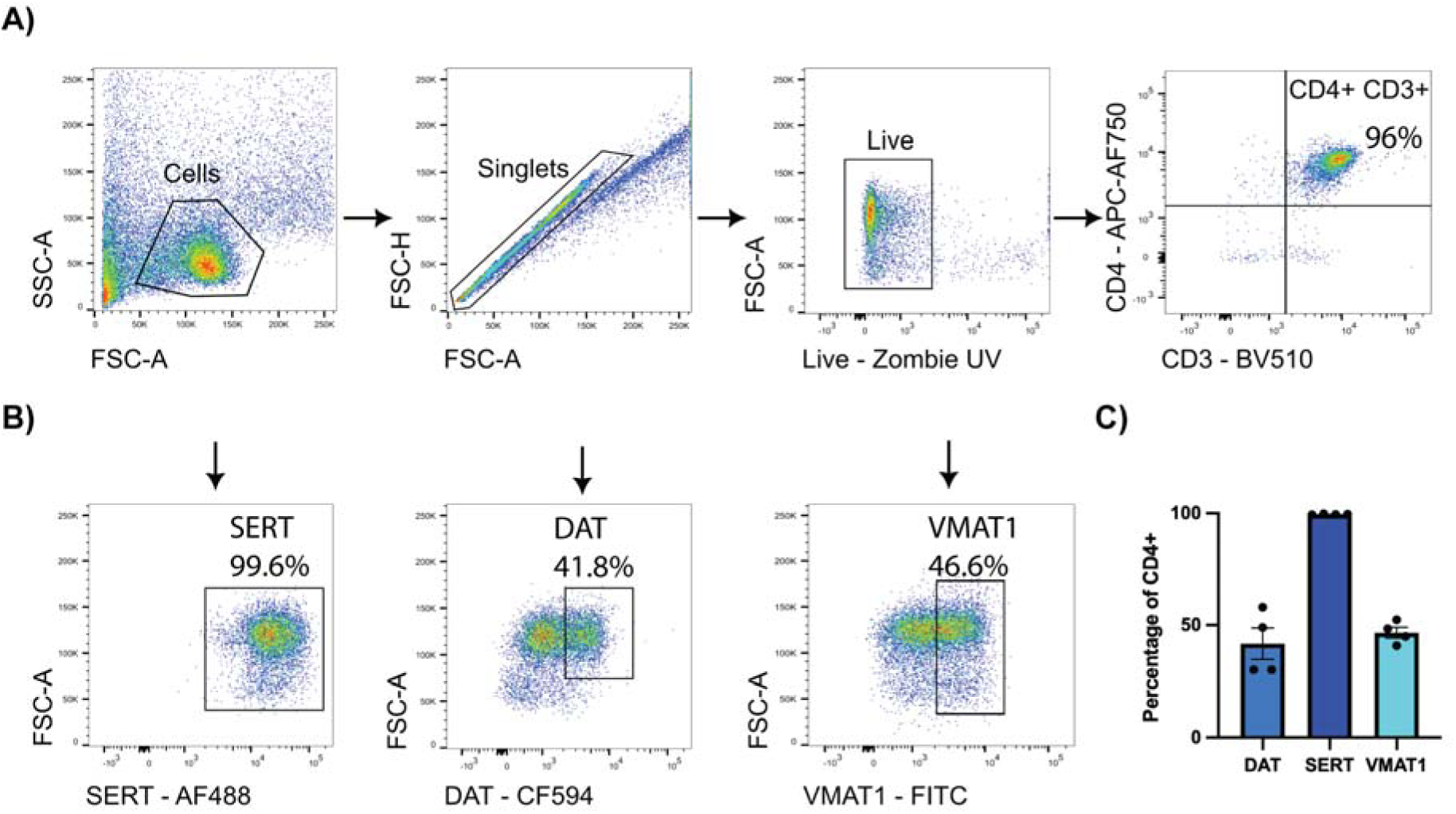
CD4+ T cells express many monoamine transporters. The gating strategy, purity analysis, and transporter expression of isolated CD4+ cell is shown. A) Lymphocytes were gated to exclude debris using SSC-A and FSC-A. Doublets were removed by plotting FSC-H against FSC-A. Live cells were gated based on low Zombie UV expression, and CD4+ CD3+ cells were subsequently gated to identify the cell population of interest. The purity of the isolated cells was approximately 96%. B) CD4+ CD3+ cells were further analyzed for expression of SERT, DAT, and VMAT1 transporters. SERT and DAT were assessed in one panel, while VMAT1 was assessed separately due to fluorophore overlap. Gating thresholds were set using single-stained controls and fluorescence-minus-one controls. C) Bar graph showing the percentage of CD4+ cells expressing each transporter.

The gating strategy that was employed for this analysis is illustrated in Figure 2. Briefly, lymphocytes were first gated to remove debris, next singlets were selected. Live cells were gated using Zombie UV viability dye. Following the selection of live cells CD4+ (APC/FIRE750) and CD3+ (Brilliant Violet 510) cells were then gated to isolate our population of interest. This resulted in a CD4+ cell purity of approximately 96%, consistent with the manufacturer’s (Biolegend) guidelines. Following isolation, cells were stained for the monoamine transporters SERT, DAT, and VMAT1. Quantitative analysis revealed 41.8 % ± 7.0 of CD4+ cells expressed DAT, 99.6% ± 0.1 expressed SERT, and 46.6% ± 2.5 expressed VMAT1 (descriptive statistical analysis, n = 4). The consistent expression of SERT suggests that serotonin clearance is an important regulatory/receiving mechanism used by CD4+ T-cells. This complements prior work that has suggested an intricate interaction between dendritic cell-released serotonin near T cells providing additional evidence for the important role serotonin and its machinery has in T cell biology^6^ . Collectively, the flow cytometry data provides conformation that the negative-selection isolation kit is functional and that CD4+ T cells express the monoamine transporters SERT, VMAT1, and DAT.

### Mass Spectrometry

Liquid chromatography-mass spectrometry (LC/MS) analysis was conducted to profile the neurochemical release content of the CD4+ T cells under both unstimulated and stimulated conditions. The released neurotransmitters are shown in Table 1. Our findings support previous work mentioned above that suggest CD4+ T cells synthesize and release dopamine^39^ and serotonin^109^. Furthermore, these results also add to the library of neurochemicals that are synthesized and/or released by CD4+ T cells. Serotonin, norepinephrine, epinephrine, histamine, and dopamine are all neurotransmitters whose signals can be detected using the dopamine waveform for FSCV described above (and are marked in the spectrum in Figure 3); however, based on the concentrations determined via MS and the placement of their redox peaks, it is unlikely that we are detecting histamine in this work.^90^ The concentrations of epinephrine, norepinephrine, and dopamine detected with MS are below the limit of detection for FSCV and therefore, may not be strongly contributing to the FSCV signal detected^98^ ^99^ ^100^; however, some dilution of the sample is required to run the MS experiment therefore it is difficult to compare absolute values of concentration detected across techniques. Nevertheless, the low level of dopamine could be due to it being internally metabolized^101^ during the resting and stimulated states. This is supported by DOPAC, a dopamine metabolite being present in significant and detectable quantities with LC/MS. Despite being present in high amounts, it is unlikely that histamine is contributing to the FSCV signal because it oxidizes at 1.4 V with FSCV^102^ and our waveform only scans to 1.3 V. Likewise, adenosine is detectable with FSCV; yet a potential of at least 1.45 V is needed to oxidize adenosine and therefore adenosine is not contributing to our FSCV results in this work. Overall, integrating the MS data with analyzing the shape of the CV and peak potentials obtained with FSCV, supports the possibility that what we are detecting with FSCV is predominately serotonin. However, it is unreasonable to rule out a contribution from catecholamines to the signal. Despite this, we want to further highlight that this work is demonstrating nonetheless that CD4+ T cells are capable of dynamically releasing neurochemicals, on the same timescale as neurons, which presents a unique and significant advance in our understanding of their communication capabilities. Future work will focus on further resolving specific neurochemical identifications to elucidate the complex communication pathways that occur between the immune system and the nervous system.

**Figure 3:**
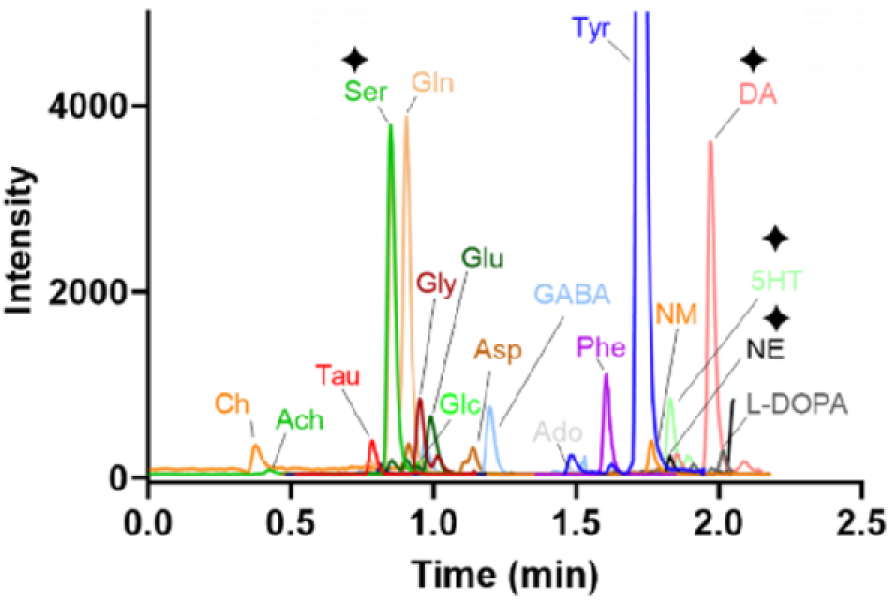
Example spectra from CD4+ T cells analyzed after 30 min of ionomycin stimulation. Cells supernatants were analyzed using LC-MS/MS with and without stimulation (control). Peaks are labelled with their respective identity.

**Table 1:** Quantitative LC/MS results demonstrate a portion of the neurotransmitters released from stimulated (with 100 µM Ionomycin) and unstimulated CD4+ T cells. (5HT, DOPAC, Dopamine concentrations were resolved in a separate set of samples). *Indicates a neurochemical that is electroactive and therefore can be detected with FSCV (with analyte-specific waveforms).

| **Neurotransmitter** | **Pre-Stim (nM)** | **Post Stim (nM)** | **% Change** |
|---|---|---|---|
| **Acetylcholine (ACh)** | 3.56 | 4.76 | 33.7 |
| **Choline (Ch)** | 25195 | 25565 | 1.44 |
| **Gamma-aminobutyric acid (GABA)** | 33.7 | 56.2 | 66.6 |
| **Glutamine (Gln)** | 61738 | 64165 | 3.93 |
| **\*Adenosine (Ado)** | 3.69 | 13.9 | 260 |
| **\*3,4-Dihydroxyphenylacetic acid (DOPAC)** | 14.9 | 10.5 | -43.0 |
| **\*Dopamine (DA)** | 0.43 | 0.16 | -16.8 |
| **\*Epinephrine (EPI)** | 0.11 | 0.49 | 340 |
| **\*Histamine (HA)** | 2.93 | 252.4 | 8515 |
| **Glutamic acid (Glu)** | 48813 | 60844 | 24.6 |
| **Glycine (Gly)** | 10468 | 13409 | 28.1 |
| **\*Norepinephrine (NE)** | 0.13 | 0.35 | 165.1 |
| **\*Serotonin (5-HT)** | 88.3 | 141 | 59.5 |

Important monoamine transport inhibitors were used to isolate specific mechanisms involved in regulating neurochemical events from CD4+ T cells (Figure 4). Experimental design is detailed in the methods. Cell viability after drug incubation was confirmed using a XTT assay (methods, Supplemental Figure 1). The objective of this assay was to assess the effect of drug incubation time on cell viability. The XTT assay is a widely used colorimetric test that uses a tetrazolium-based compound, (2,3-Bis-(2-Methoxy-4-Nitro-5-Sulfophenyl)-2H-Tetrazolium-5-Carboxanilide) to quantify metabolically active or viable cells. In this assay, the water soluble XTT compound is converted to an orange-colored formazan product by actively respiring cells. Analysis of the XTT assay results across different drug incubation time points with reserpine indicates that prolonged incubation has only a minimum effect on cell viability. The percentage viability of cells after 5 hr reserpine incubation was calculated as 89.1% compared to the 0 hr drug incubation (control). This confirms that the 5-hour drug incubation exerts minimum effect on cell viability (see Supplementary Table 1 for results).

**Figure 4:**
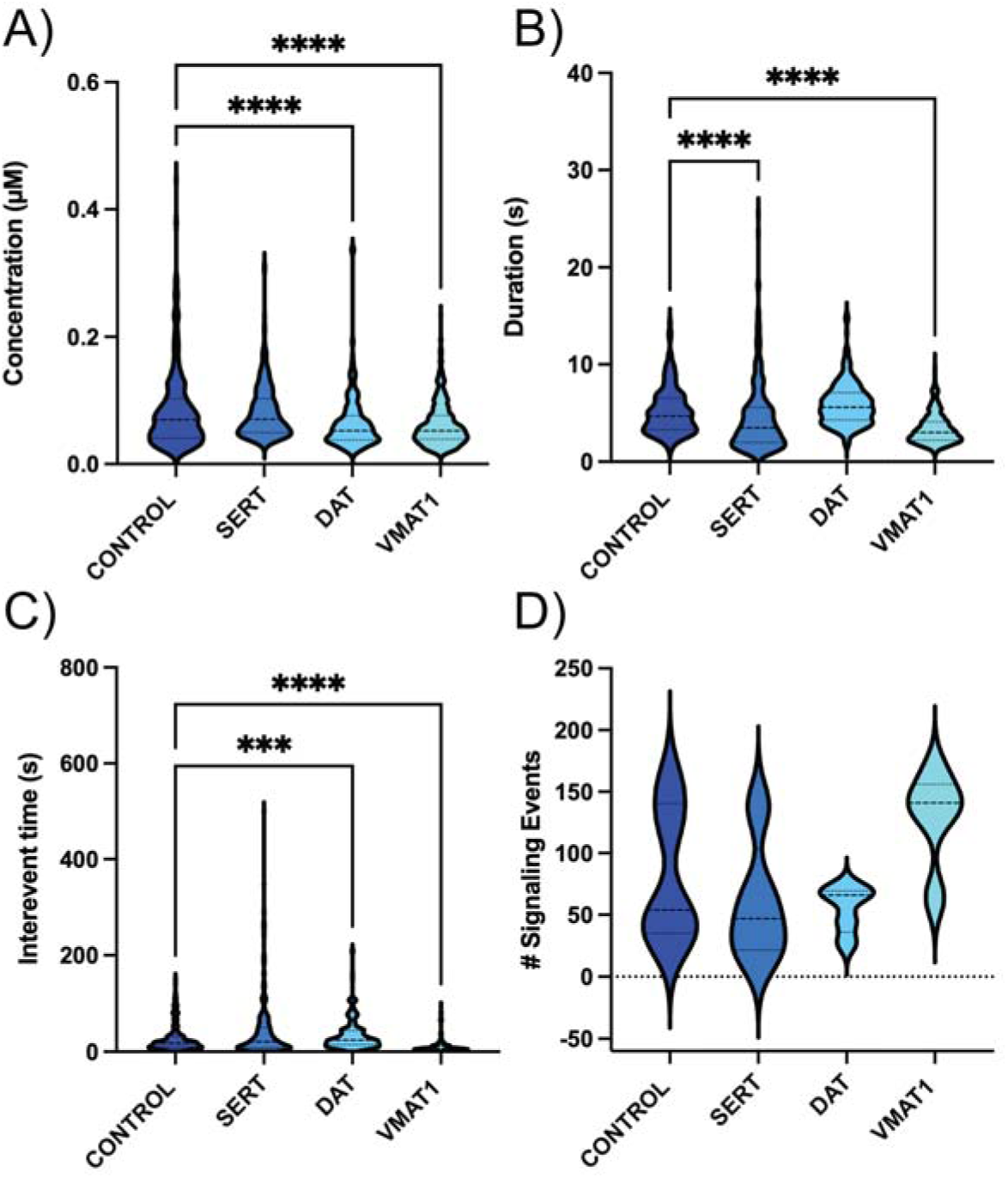
CD4+ T cells use a complex network of transporters to control the release and reuptake of subsecond neurochemical release. The data presented includes parameters such as neurotransmitter concentration, release duration, inter-event interval, and the number of signaling events observed. (Data was assessed using a Kruskal-Wallis test p <0.0001 and Ordinary One-Way Anova, and outliers were removed using the Grubbs test for outliers, n = 5 cell plates for each column).

### SERT Contributions to Subsecond CD4+ T cell Signaling

The concentration of neurochemical released from these cells is similar to released concentrations by neurons (Figure 4)^88,103–105^. The monoamine transporter SERT, is predominantly responsible for re-uptake of serotonin and other neurochemicals into the neurons or cells ^106^. Here, we provide evidence that inhibiting SERT activity causes changes in the duration of the measured neurochemical signaling events. This supports the idea that SERT plays a role in neurochemical transport in these cells (Figure 4, Kruskal-Wallis test p = .0540, n = 5). Our flow cytometry data confirmed that SERT is on the surface of over 99% of the CD4+ T cells isolated, and therefore it is not unexpected that it could play a role in reuptake of what we speculate is serotonin release. For these experiments, cells were incubated with citalopram for 5 hrs in an incubator (inhibited cells). A separate plate of cells was tested without drug incubation (control). The concentration, inter-event time, and duration of each transient event measured by FSCV was determined with and without an inhibitor present and these values were compared to assess the extent to which inhibition of various transporters impact transient release. On average, CD4+ T cells release 84.2 ± 3.1 nM of serotonin in control conditions and 82 ± 2.4 nM after SERT incubation (p > 0.05). For simplicity, we have assumed that, based on our data, that a large portion of our signal is from serotonin and therefore have calculated the relative concentrations of events based on a pre-calibration for serotonin in vitro. We recognize that this could be over-reporting the concentrations contributing from serotonin if dynamic co-release is occurring; however, because FSCV’s strength lies in comparing relative changes over time, we use this to compare changes in estimated concentrations in response to drug and not to specifically quantitate exact amounts secreted. Despite no significant changes in concentration after transport inhibition, we observed a significant change in the duration of the events (5.2 ± 0.1 s in the control vs. 4.5 ± 0.2 s after SERT) indicating that less is accumulating in the extracellular space when the transporter is blocked. This change in duration and concentration was not expected, as we anticipated a slight increase in both after SERT inhibition due to extracellular accumulation. We speculate that other transporters and receptors on the surface of the cells can compensate and interfere with this inhibition leading to overall net-zero change in the neurochemical available in the extracellular space. Future investigations could assess the alteration in transporter expression levels upon SERT inhibition to resolve whether a fast-acting compensatory mechanism exists. Neurons have other reuptake transporters such as Excitatory Amino Acid Transporters (EAATs), which are traditionally classified as glutamate uptake transporters^107,108^, or sodium dependent transporters which are responsible for uptake of a range of neurochemicals^108,109^. Additionally, the average of these values (concentration, duration, interevent time), is not truly representative of the individual events. At times, we observe rapid subsequent release of neurochemical, only a few seconds apart, whereas other times we observe several minutes in between events and the events in this scenario are much larger and longer in duration. Because of the biological variability in signaling, comparing averages is not necessarily a comprehensive assessment. Lastly, there is no statistically significant difference for interevent-time, and number of signaling events between the SERT inhibition and control populations (p > 0.05, n = 5). Overall, when inhibiting this transporter, we observe some significant changes in the time scale of the signaling events, but no significant changes in the quantity released or the number of release events. Based on these results it is evident that the serotonin transporter SERT, can contribute to the duration of the event within CD4+ T cells yet isn’t significantly impacting how much is readily available for signaling. Further investigation using a combination of techniques will be used to clarify SERT’s mechanism in these cells.

### DAT Contributions to Subsecond CD4+ T cell Signaling

DAT is a transporter that is responsible for both reuptake and release of a variety of neurochemicals, primarily dopamine^110,111^. GBR 12909, a potent inhibitor of DAT^112^, was used to inhibit DAT to quantitate the extent to which DAT contributes to the mechanism of CD4+ T cell signaling. Based on flow cytometry results, ≈ 42% of the CD4+ T cells express DAT (Figure 2). A significant decrease in concentration released is observed when compared to the control data (Kruskal-Wallis test, p = .0001 n = 5). On average, CD4+ T cells release 64.7 ± 2.6 nM of serotonin after DAT inhibition. Additionally, a significant increase in the interevent time and number of events was observed. The interevent time changes to 33.6 ± 1.9 s and the number of events changed to 55 ± 8.5 after DAT inhibition. This indicates that the inhibition of DAT influences the frequency by which CD4+ T cells release upon ionomycin stimulation. We observed no significant change in the duration of the events (5.2 ± 0.1 s in the control vs. 5.9 ± 0.1 s after DAT inhibition) indicating that DAT is not likely to be responsible for reuptake of serotonin back into the cell. Based on these results, we cannot draw definitive conclusions regarding the role of DAT in these cells; however, further studies are warranted to elucidate its function within CD4⁺ T cell neurochemical signaling.

### VMAT1 Contribution to Subsecond CD4+ T cell signaling

VMAT 1 is an important transporter involved in neurotransmitter release via repackaging of neurochemicals within intracellular vesicles^113^. VMAT1 is responsible for helping package neurotransmitters in vesicles, and trafficking vesicles to the surface of the neuron or cell and releasing its contents^114,115^. As stated earlier our flow cytometry results indicated that VMAT 1 is present on 47% of the CD4+ T cells. Its presence indicates that it could play a role in signaling.

To investigate its possible role, reserpine was employed to inhibit VMAT 1 function. Inhibition of this transporter was expected to demonstrate a decrease in concentration, duration, and the quantity of signaling events due to a decrease in internal packaging. Additionally, it was expected that the interevent time would increase. The observed results showed a significant decrease in concentration compared to the control where the average signaling concentration drops to 60.8 ± 1.3 nM (p = 0.0001 n = 5). Likewise, the average duration decreased to 2.9 ± 0.1 s (p = 0.0001, n = 5). These results indicate that reserpine likely inhibits the amount of neurotransmitters from these cells via VMAT 1. Interestingly, we observed an immediate decrease in interevent time after reserpine incubation, indicating more frequent release (p=0.0001). This result was perplexing provided that less concentration was measured. We speculate that prior to administration of reserpine, the vesicles have neurotransmitter loaded and packaged in them, and after addition of reserpine, the vesicles are forced to empty, causing a rapid increase in release^116^. This would lead to more signaling events at a higher frequency, but with lower concentrations as the vesicles would not be refilling, and overall, there would be a lower concentration being released during the duration of the experiment. Additionally, because we observed significant changes in release frequency upon transporter inhibition, we suggest that the release is likely partially through exocytosis (via VMAT 1). Overall, these results indicate that VMAT 1 is likely to be partially responsible for release of packaged neurotransmitters in CD4 +T cells, yet future work should further investigate the mechanism of VMAT1 in CD4+ T cells.

## Conclusion

This paper lays the foundation for investigating CD4+ T cell-based neurochemical signaling. These results collectively substantiate our hypothesis that CD4+ T cells release neurotransmitters on a sub-second timescale. Utilizing mass spectrometry, we have precisely measured the released quantities of multiple neurotransmitters, with some being detectable via our electrochemical techniques and others requiring complementary methods for characterization. Notably, our current data suggests that our detection methods predominantly capture serotonin release from these cells. Further investigation employing multiple analytical tools may resolve additional nuances in the complex dynamics of neurotransmitter release from CD4+ T cells. Ultimately, we predict that these findings, along with any future discoveries stemming from this research, will further resolve the communication/signaling pathways between the immune and nervous systems that could contribute to disease progression. Furthermore, understanding these pathways could identify potential therapeutic targets for future interventions in related diseases.

## Acknowledgements

The authors would like to acknowledge our appreciation to the flow cytometry core at the University of Cincinnati College of Medicine for their support and access to resources. Figure 1 was created in BioRender. (2025) https://BioRender.com/2j327q7.

## Author Contribution Statement

AMS and FA performed fast-scan cyclic voltammetry (FSCV) experiments, data analysis and wrote the manuscript. AKB performed flow cytometry and data analysis. TKA and SO performed immunoassays and analysis. IB and RTK performed mass spectrometry analysis and wrote the methods for the MS experiments. AER contributed to the conceptualization of the project, manuscript writing and editing.

