## Supplemental File for "The Speed of Immunity: Sub-Second Neurochemical Signaling from CD4+ T Cells"

404 Crosley Tower

Cincinnati, OH 45221-0172

Office #: 513-556-9314

Email: [Ashley.ross@uc.edu](mailto:Ashley.ross@uc.edu)

^*^Corresponding author

^2^University of Michigan

Department of Chemistry

930 N. University Avenue

Ann Arbor, Michigan 48109

Keywords: neuroimmune, immune cells, neurotransmitters, electrochemistry, voltammetry, catecholamine, serotonin

**Supplementary Table 1:** Average absorbance values of cells after drug incubation at different time points using XTT cell viability assay

| Incubation Time | **450 nm** | | | | **660 nm** | | | |
| --- | --- | --- | --- | --- | --- | --- | --- | --- |
|  | Buffer+ Cells+  No drug | Buffer+  Cells+  Drug | Buffer+  No cells+ Drug | Buffer only | Buffer+  Cells+  No drug | Buffer+  Cells+  Drug | Buffer+  No cells+ Drug | Buffer only |
| **0 h** | 0.145 | 0.139 | 0.084 | 0.083 | 0.065 | 0.059 | 0.037 | 0.038 |
| **2.5 h** | 0.149 | 0.134 | 0.082 | 0.081 | 0.057 | 0.052 | 0.037 | 0.037 |
| **5 h** | 0.120 | 0.131 | 0.082 | 0.081 | 0.054 | 0.061 | 0.037 | 0.038 |
